# The interplay of information and spatial dimension in regulating early multicellular life cycles

**DOI:** 10.64898/2026.12.21.775709

**Authors:** Sabahat Defne Plattürk, Eric Libby

## Abstract

The evolution of complex multicellular organisms from unicellular ancestors represents a major evolutionary transition. A key step in this transition is the evolution of developmentally regulated life cycles, which coordinate cell division and multicellular reproduction. Previous studies have shown that sources of cell-level information vary in their capacity to regulate multicellular life cycles, but have largely focused on one-dimensional filaments. Yet early multicellular groups can grow in different spatial dimensions, giving rise to structures such as 1-D filaments, 2-D sheets, and 3-D trees. Here, we investigate how spatial dimensionality affects the capacity of cell-level information to regulate a simple multicellular life cycle in which multicellular reproduction occurs by fragmentation. We use spatially explicit simulations to compare the life cycles that emerge when fragmentation is either stochastic or determined by a source of cell-level information: cell age, physical stress, or time since reproduction failed due to spatial constraints. We find that all three information sources facilitate precise life cycle regulation in 1-D filaments but not in higher dimensions. Despite perfect sensing of information and deterministic rules for fragmentation, the resulting life cycles in higher dimensions are characterized by significant variation in basic life cycle properties, including the size of the parent group at reproduction, the number and size of daughter groups, and the timing of reproductive events. Indeed, stochastic fragmentation can even produce more regular life cycles than deterministic fragmentation in 3-D. These results indicate that the regulatory potential of cell-level information depends on the spatial structure of multicellular groups. Thus, the initial form of multicellularity may create or restrict opportunities for the evolution of developmental regulation and increased multicellular complexity.

## Introduction

The evolution of multicellularity has had profound effects on the course of life on Earth, giving rise to complex organisms such as animals, plants, and fungi [1–5]. Yet multicellularity can take many forms, from loose collections of cells to functionally integrated organisms [6]. Empirical and theoretical studies have shown that simple forms of multicellularity can emerge readily from unicellular populations [7–10]. But many of these early forms may be unstable or otherwise limited in their capacity to evolve further multicellular complexity [11, 12]. Growing evidence highlights the importance of the initial form of multicellularity in shaping future evolutionary trajectories [13–16]. In this regard, distinctions are often drawn between obligate and facultative multicellularity or between clonal and aggregative development [11, 17, 18]. However, other aspects of multicellularity may also play a significant role in influencing which multicellular adaptations evolve. Here, we consider the role of an underexplored factor: spatial dimensionality.

While multicellular organisms usually live in three-dimensional worlds—with possible exceptions in confined spaces—their growth may be characteristic of different spatial dimensions and thus subject to different constraints [19, 20]. For example, there are many multicellular organisms shaped as chains or filaments, such as the cyanobacterium *Nostoc punctiforme* [21]. In these organisms, constituent cells reproduce along a single axis, making the organism’s growth effectively one-dimensional (1-D). Of course, the chain or filament can bend and twist so that it occupies a higher-dimensional space, but its growth remains along only one dimension. A consequence of this growth is that all cells are connected to two other cells except for the two terminal cells, which each have one connection. The limited number of connections between cells can have negative effects in some contexts when compared to unicellular ancestors, such as slower rates of population growth and adaptation, especially in cells that reproduce by budding [22, 23]. It can also offer advantages by facilitating exchange between functionally different cells, e.g. nitrogen-fixing and photosynthesizing cells in cyanobacteria [24–26].

There are reasons to suspect that the spatial dimensionality of multicellular growth may have more general consequences for the evolution of multicellularity [27]. In the earliest stages of multicellularity, the “organism” is little more than a group of cells and often only a mutation away from unicellularity [28, 29]. Multicellular reproduction may therefore rely heavily on stochastic processes in the absence of mechanisms regulating the life cycle [30–32]. A key step toward increased multicellular complexity may be the evolution of more controlled life cycles (see Fig. 1) [33–36]. Theoretical work has shown that by harnessing reliable information, even imperfectly, regulated life cycles can emerge and replace those relying on purely stochastic processes for reproduction [37, 38]. Although information can come from external sources such as the environment, it may also be produced by the organism itself. As cells in an organism grow and reproduce, they generate information, manifest in differences in cell-level properties such as cell age, physical stress, or ability to reproduce [22, 31, 39]. This information can be coupled to gene regulation to give rise to complex behaviors and structures; indeed, this is the raw material for developmental programs [40–43]. Thus, by affecting cellular connectivity and reproduction, spatial dimensionality can alter the production and propagation of information and, in turn, the potential for the evolution of regulated life cycles.

**Figure 1.**
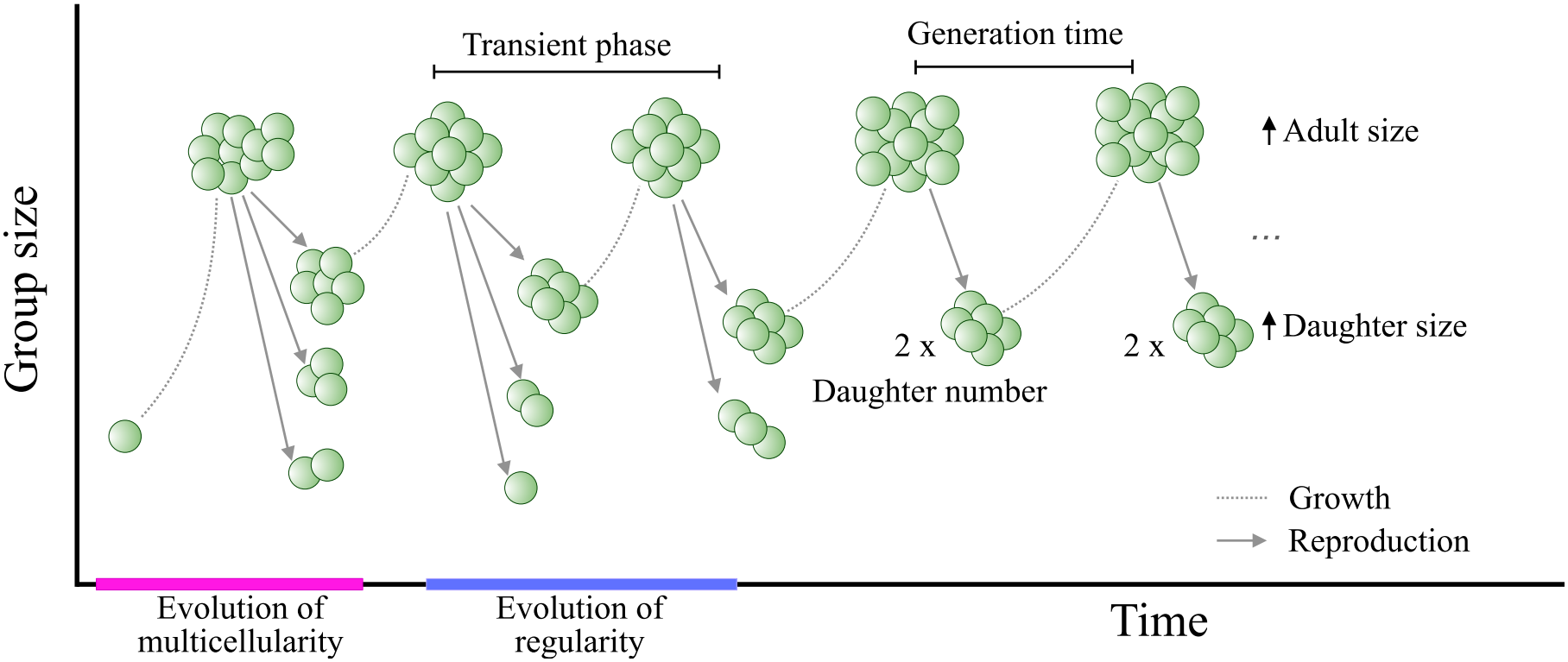
Schematic of the transition toward a more regular life cycle. We assume that at its onset the multicellular life cycle relies on stochastic processes. Subsequent mutations may arise that connect multicellular reproduction to cell-level information. These mutations may produce more regular life cycles, but steady-state behavior is only reached after a transient phase. The life cycle then becomes more repeatable and has characteristic properties, such as reproductive time, daughter number, daughter size, and size at reproduction (adult size). This greater regularity may facilitate the evolution of additional complexity.

In this study, we investigate how the spatial dimensionality of early multicellular groups influences the ability to generate regular life cycles. We choose a simple multicellular life cycle in which cells grow in clonal groups, and groups reproduce through fragmentation by severing a cell-cell connection [22, 28, 32, 44]. We use a spatially explicit computational framework to simulate this life cycle across thousands of generations in 1-D filaments, 2-D sheets, and 3-D trees. We first characterize the properties of these life cycles assuming that fragmentation is purely stochastic. We then consider the consequences of tying fragmentation to three different sources of cell-level information: cell age, physical stress, and time since reproduction failed due to spatial constraints. We find that in one-dimensional multicellularity, these information sources can be used to generate regular life cycles. In contrast, for higher-dimensional multicellularity, the information is less reliable, to the point that purely stochastic fragmentation actually produces less variability in life cycles.

Ultimately, our work demonstrates that spatial dimensionality can strongly influence the evolution of regulated life cycles, either facilitating the addition of developmental control or limiting its advantages over stochastic processes.

## Materials and methods

We study multicellular life cycles in different spatial dimensions using spatially-explicit, discrete-time simulations. Each simulation begins with a single cell at time *t* = 0. We iterate simulations using the time step Δ*t* = 0.01 and track the growth and reproduction of a multicellular lineage for thousands of generations. Cells reproduce via budding and remain connected to their mother and daughter(s), thereby forming a multicellular cluster. Reproductive times for cells are sampled randomly from a normal distribution N(1,0.1) separated into 50 discrete windows. We distinguish between spatial dimensions in terms of the maximum number and locations of daughters. In 1-D filaments, cells can only reproduce to their right or left, in 2-D sheets a cell can have at most 6 neighbors (Hexagonal Lattice), and in 3-D trees a cell can have at most 12 neighbors (Face Centered Cubic Lattice), see Fig. 2. The location of daughters is determined randomly from available spaces. A cell can fail to reproduce if there is no available space.

**Figure 2.**
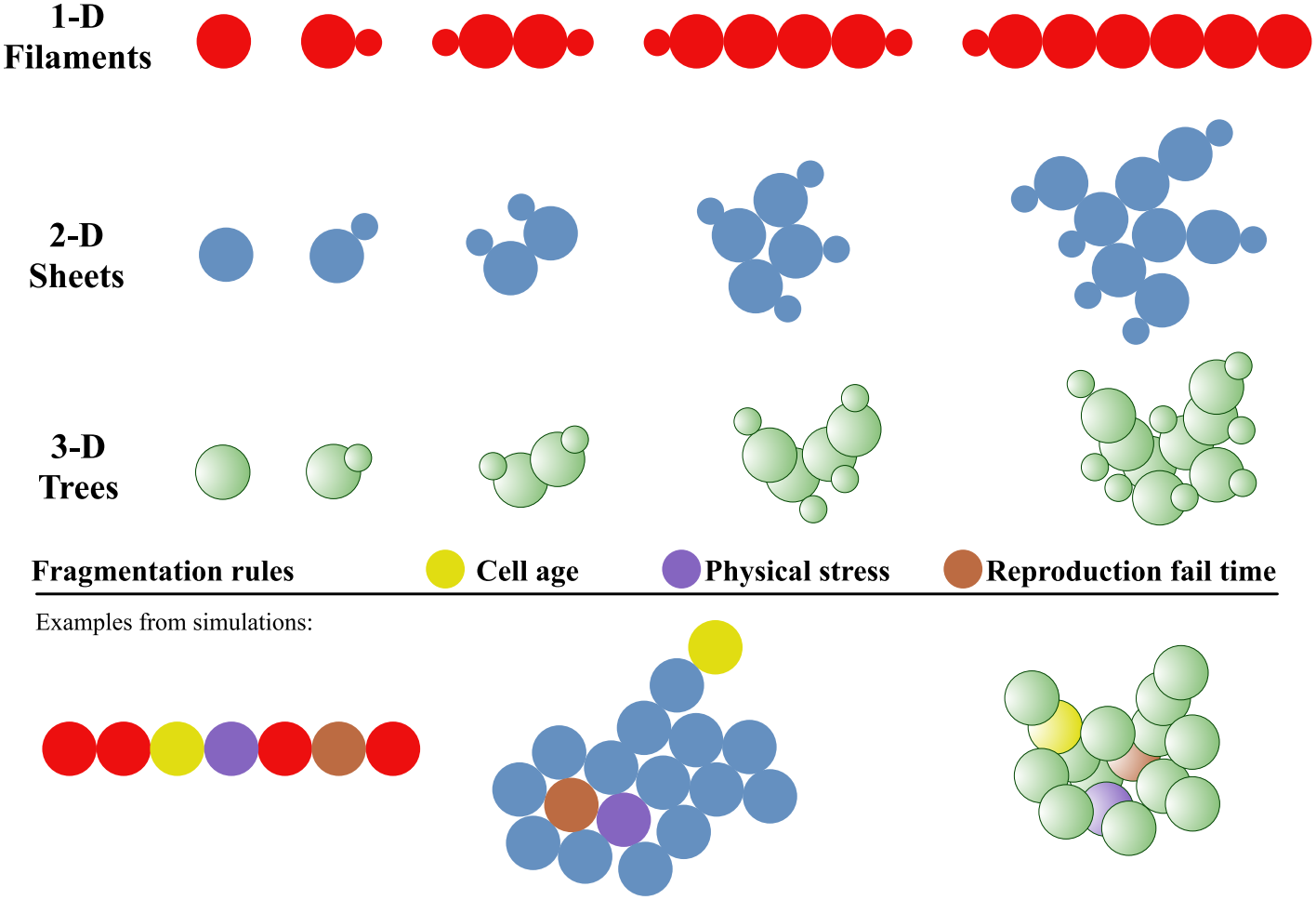
Schematic of the structure of computational simulations in different spatial dimensions. In 1-D, cells grow in filaments. Each cell can have at most 2 neighbors, one on either side. In 2-D, cells grow in sheets. We use a hexagonal lattice to model growth, so each cell can have at most 6 neighbors. In 3-D, cells grow as trees. We model growth using a face-centered cubic lattice, so each cell can have at most 12 neighbors. In every dimension, fragmentation events can be triggered either stochastically or following a deterministic rule based on a source of cell-level information. We consider three sources of information: cell age, physical stress, and reproduction fail time. The colored groups at the bottom show examples from our simulations in which the different sources of information would trigger fragmentation in different places.

Multicellular reproduction occurs via fragmentation, when a cell-cell connection is severed. These so-called fragmentation events are triggered by rules, which are implemented in isolation in our simulations. We consider four different rules: three “deterministic” that connect fragmentation to some type of cell-level information and one “stochastic” that uses a randomly generated value and serves as a point of comparison. Each rule is defined in terms of a threshold parameter *θ*, which is chosen to produce a target daughter size. Specifically, we fit *θ* to minimize the Euclidean distance between the size of the largest daughter and the target size of 200. Below we describe how each fragmentation rule is implemented in our simulations.

### Reproduction fail time

Since there is a limited amount of space around cells in our simulations, each cell will eventually fail to reproduce. We track when this event first occurs (*f*_*i*_) for each cell *i*. When the elapsed time in the simulation (*t* − *f*_*i*_) exceeds the threshold *θ*, we break the corresponding cell’s oldest connection.

#### Physical stress

For each cell *i*, we calculate the number of cells *b*_*i,j*_ connected to each of its *j* branches (via its mother and daughters). We order the branches so that the one with the largest number of cells connected is *j* = 1 and the second is *j* = 2, etc. If a cell does not have two connections then we simply set *b*_*i*,2_ = 0. We assume that physical stress is high if a cell has two branches with a large number of cells, i.e. *b*_*i*,1_ and *b*_*i*,2_ are greater than some threshold *θ*. When this rule is triggered, we break the cell’s oldest connection.

#### Cell age

For each cell, we record the time when it was born *a*_*i*_. The age of each cell is then *t* −*a*_*i*_ and when this exceeds a threshold *θ*, we assume that cell dies and severs all of its connections. We note that this is the only rule that includes cell death in our simulations.

#### Stochastic in time

At each time step, we randomly sample a number *p*_*i*_ from a uniform distribution *U* (0, 1) for each cell *i*. If *p*_*i*_ *< θ* then we break that cell’s oldest connection.

When a fragmentation event is triggered, the multicellular cluster splits into 2 or more clusters. We count the number of cells in each resulting cluster and keep the largest cluster, removing all the smaller ones. We then update the information for each cell in the surviving cluster. In particular, we check cells that had previously failed to reproduce, and if there is available space we assign them a new reproductive time. We then continue the process of simulating multicellular growth and reproduction.

We run simulations until we obtain 50, 000 fragmentation events after an initial transient phase. We determine when the transient phase has ended by tracking the change in the average adult size. Specifically, we compute a running mean of the adult size at reproduction for windows of length 500 events, and stop when the absolute change is less than 0.01 between consecutive windows. The fragmentation results before this point are considered as the transient phase and not included in our results. All simulations were performed in MATLAB R2026a, and the code is publicly available at [45].

## Results

We begin by exploring scenarios in which multicellular reproduction occurs randomly; that is, there is a probability for each cell to break a connection at every time step. Fig. 3 shows the results of sample simulations in which the breaking probability was tuned in each dimension to give an average size of 200 cells for the largest daughter. Since fragmentation occurs stochastically, there is variation in the daughter size, so though the mean is 200, the sizes typically vary between approximately 50 and 600 cells. If we compare between dimensions, we find that the variance increases as we move from 1D to 3D (1D: *σ*^2^ = 4876, 2D: *σ*^2^ = 6854, 3D: *σ*^2^ = 8270). The autocorrelation coefficient also increases from 1D (0.652) to the higher dimensions: in 2D (0.969) and in 3D (0.985). The higher autocorrelation coefficient causes the higher-dimensional time series to fluctuate less rapidly. Thus, when a daughter is below average, the next reproductive event is also likely to produce a daughter below average in size. The increased variance and autocorrelation in the higher dimensions are a consequence of differences in the connectivity of cells. In a 1D filament with *N* cells there are 2 connections that can be severed to produce a pair of offspring of sizes 1 and *N* − 1. By contrast, there are approximately *N/*2 connections in 3D clusters that, when severed, will result in a 1-cell daughter. This means that higher dimensions more often produce small-sized offspring, so if the mother is above (or below) average, then it will tend to stay that way.

**Figure 3.**
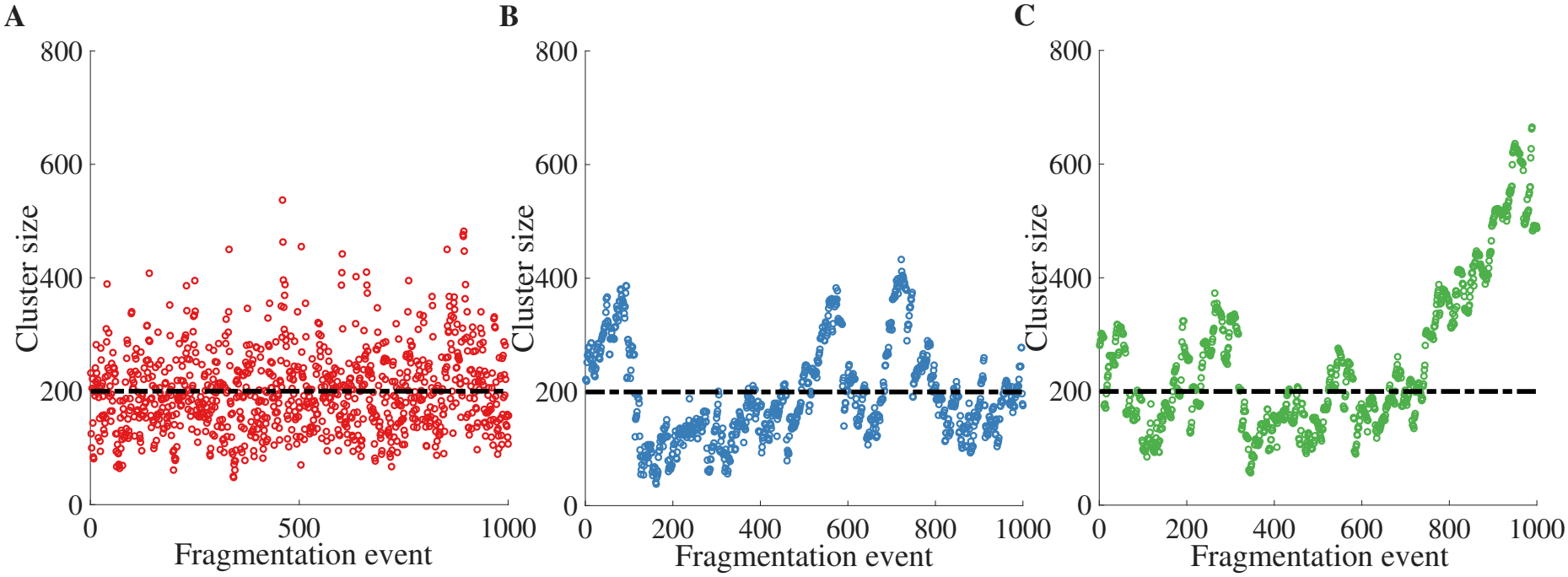
Stochastic fragmentation across spatial dimensions. The graphs show the size of the largest daughter for 1000 fragmentation events in 1-D (A), 2-D (B), and 3-D (C). The probability that a cell severs a connection (*θ*) was tuned to produce the same mean size of the largest daughter: 200 cells (black dashed line). Both the variance and the autocorrelation increase with increasing spatial dimension.

Next, we consider deterministic scenarios where we trigger fragmentation events by using information-based rules. For each rule in each dimension, there is a threshold parameter *θ* that can be tuned to give rise to different sizes of the largest daughter. Fig. 4A-C shows that in 1D filaments we can adjust the threshold (*θ*) for each rule to select for a target daughter size. This is not always true in higher dimensions. For example, in 3D there is a limit to how small the mean size of the largest daughter can be using the reproduction fail time rule. This lower bound of approximately 192 cells stems from the fact that in three dimensions it takes a large enough group size before spatial limitations emerge to cause reproduction to fail. By contrast, in one-dimensional filaments when cells reproduce via budding, even groups as small as 3 cells experience spatial limitations; i.e., the middle cell cannot reproduce. As a consequence of these effects, we choose a target daughter size that can be reached by every rule in every dimension to enable comparison.

**Figure 4.**
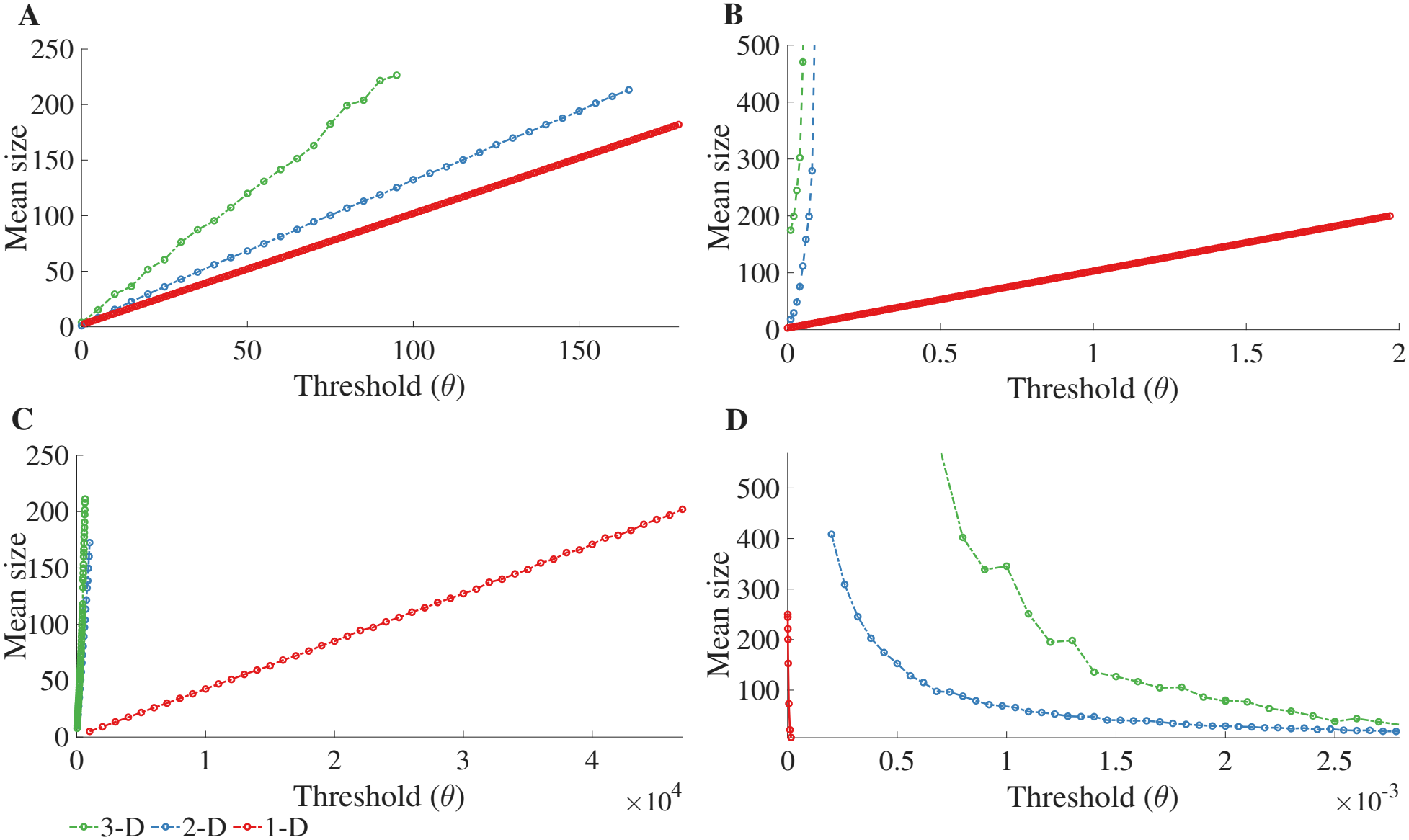
Daughter sizes for different *θ* values in each dimension. A) The mean size of the largest daughter is shown as a function of the threshold value *θ* using the physical stress rule across spatial dimensions. The colors indicate the spatial dimension: 1-D (red), 2-D (blue), and 3-D (green). For this rule, the daughter size increases linearly with the value of *θ*. B) and C) have the same structure as A) but using the reproduction fail time rule and the cell age rule, respectively. In both cases, the relationship between daughter size and *θ* is linear in 1-D but superlinear in higher dimensions. D) The plot has the same structure as A) but using the stochastic rule. Since the threshold (*θ*) is the probability that a cell breaks a connection, the mean size decreases as *θ* increases.

We also note from Fig. 4 that the sensitivity of daughter size to the threshold *θ* differs across spatial dimensions. For example, Fig. 4C shows that for the cell age rule, small differences in *θ* have a much larger effect in 2D and 3D than in 1D. Selecting for daughters between 1 and 200 cells in 1D requires a value of *θ* between 0 and 4.7* 10^4^, but in higher dimensions the range for *θ* is reduced to between 0 and 0.063 * 10^4^. These differences in *θ* mean that if a multicellular group changes spatial dimension, then the same rule and threshold will typically result in significantly different daughter sizes.

We select a target cluster size of 200 cells for the largest daughter and fit the *θ* parameter for each rule in each dimension. Fig. 5 shows sample trajectories of fragmentation events using the fitted *θ* parameters across dimensions for each rule. We find that in 1D, every deterministic rule is able to fragment so as to reliably produce a 200-cell daughter. Indeed, the noise (std/mean) for these sequences of fragmentation events is close to 0. In contrast, 2D and 3D clusters could not produce the targeted daughter size without some variance, regardless of the rule. The extent of this variation differed between rules and dimensions. For example, the reproduction fail time rule in 2D and 3D produced greater noise than any other rule in any dimension, including the stochastic rule. The noise was generally higher in 3D compared to 2D (and 1D) except for the case of cell age, where in 2D it produced more noise.

**Figure 5.**
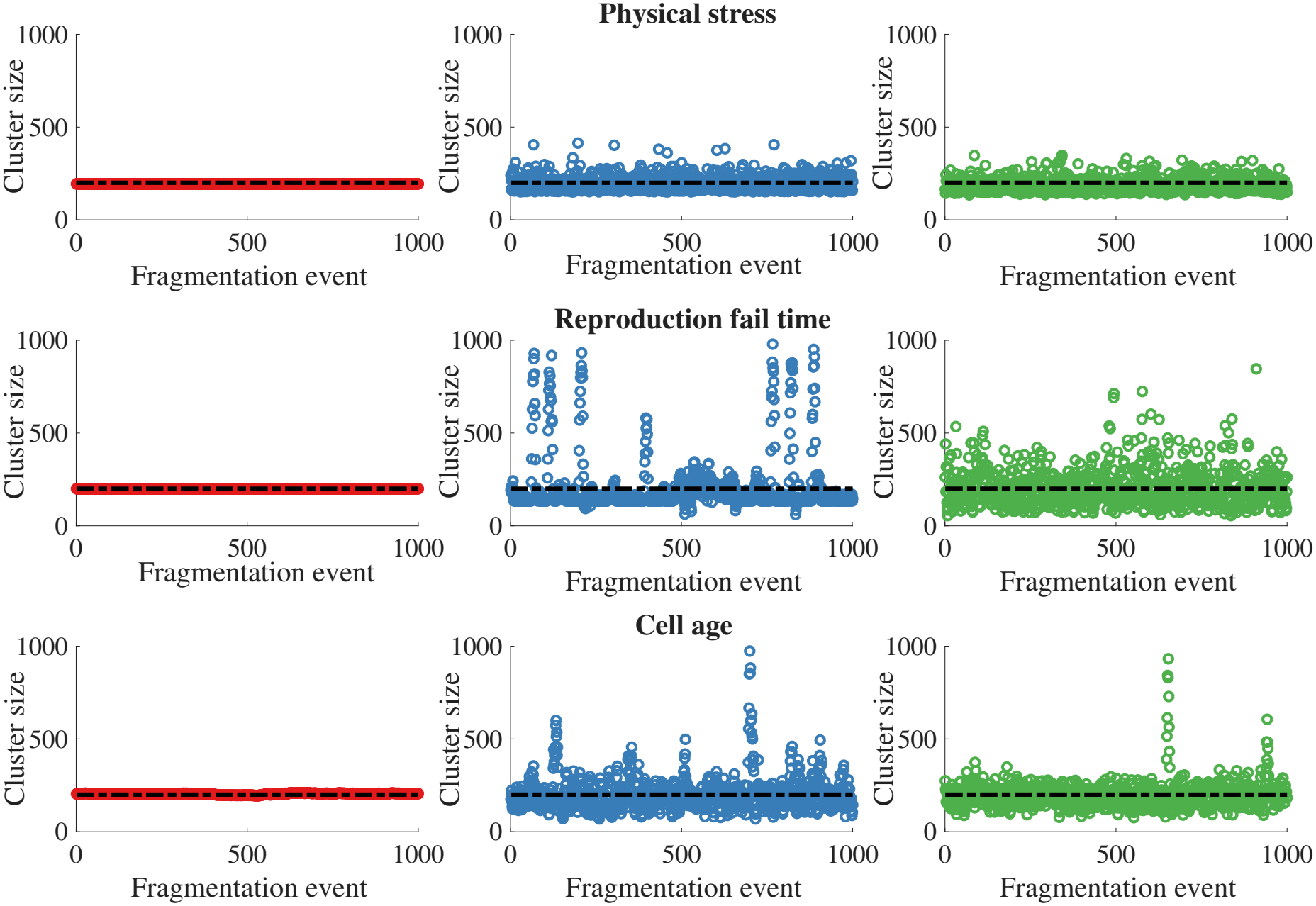
Deterministic rule-based fragmentation across spatial dimensions. For each fragmentation rule, we plot the size of the largest daughter for a sequence of 1,000 fragmentation events. The black dashed line shows the target daughter size of 200 cells, and the colors indicate the spatial dimension: 1-D (red), 2-D (blue), and 3-D (green). For all rules, the 1-D filaments regularly produce daughters of the target size. By comparison, 2-D and 3-D simulations exhibit a wider range of daughter sizes and are more similar to each other than to the 1-D simulations. Among the rules, reproduction fail time produces the highest variance in both 2-D and 3-D.

One other difference we observed in simulations using deterministic rules was the occasional production of large daughters, i.e., daughters of 1000+ cells. We never observed such cases in 1D or 3D, but did find examples in 2D simulations using cell age or reproduction fail time rules. The reason 2D is more likely to generate such behavior can be seen in a simple case study of groups that fragment according to reproduction fail time. Fig. 6A shows the distribution of times since a failed reproductive event in a 2D group that will eventually fragment to produce an average-sized daughter. The population is mixed with actively reproducing exterior cells and a cluster of interior cells that failed to reproduce and will soon trigger the fragmentation rule. In contrast, Fig. 6B shows the distribution of times in a group that will eventually fragment into a large daughter of 1000+ cells. Here, the cells have all reproduced recently and few have failed to reproduce. This state means that multiple rounds of cell reproduction will happen before the rule is triggered, giving rise to a large group (see Fig. 6C).

**Figure 6.**
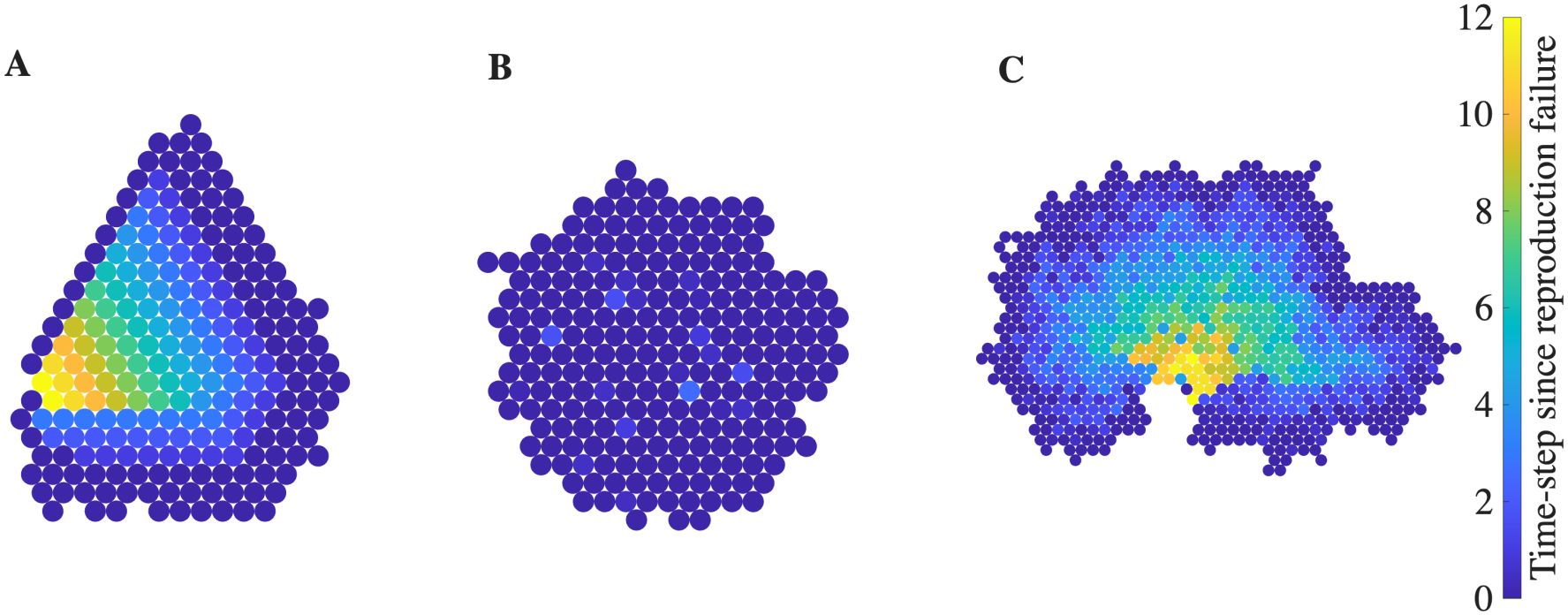
Mechanism underlying the production of unusually large daughters in 2-D. A) We show a snapshot from a sample 2-D simulation that will produce an average-sized daughter. Each circle is a cell and its color indicates the time elapsed since it failed to reproduce (from 0 in dark blue to 12 in bright yellow). Here, an inner cell failed to reproduce early on, which will cause the group to fragment soon. B) We show another snapshot of a group similar in size to that in A) that will eventually produce a large daughter. A small collection of cells have just failed to reproduce, but there are no older failed reproductions. It will take multiple rounds of cell division before the group fragments. C) This is the same group as in B) but right before fragmentation. The group has now grown much larger and is about to fragment to produce a large daughter.

In our simulations, we assume that cell reproduction has some intrinsic noise so that, although there is an average time for cells to reproduce, there is still variation. Nonetheless, it is possible that two cells may have the same information at the same time and trigger simultaneous fragmentation events, resulting in a multiple birth. This could occur because the fragmentation rule is not based on the timing of reproduction, e.g., the physical stress rule, or it could occur because we discretize time, albeit in small windows (cells reproduce in any of 50 windows between 0.8 and 1.3). Fig. 7 shows the relative frequency of multiple births across rules and dimensions. In one dimension, we find no instances of multiple births when reproduction follows deterministic rules. This changes in higher dimensions, where the majority of reproductive events involve multiple births. Whether these multiple births typically result in 3, 4, or more daughters depends on the rule and the dimension. The most common type of fragmentation event in 3-D produces four or more daughters for every rule, but in 2-D we see differences between rules. For instance, the reproduction fail time rule in 2-D produces 3 daughters most frequently (*>* 80% of events), while the other two rules produce 4+ daughters—even more often than they do in 3-D.

**Figure 7.**
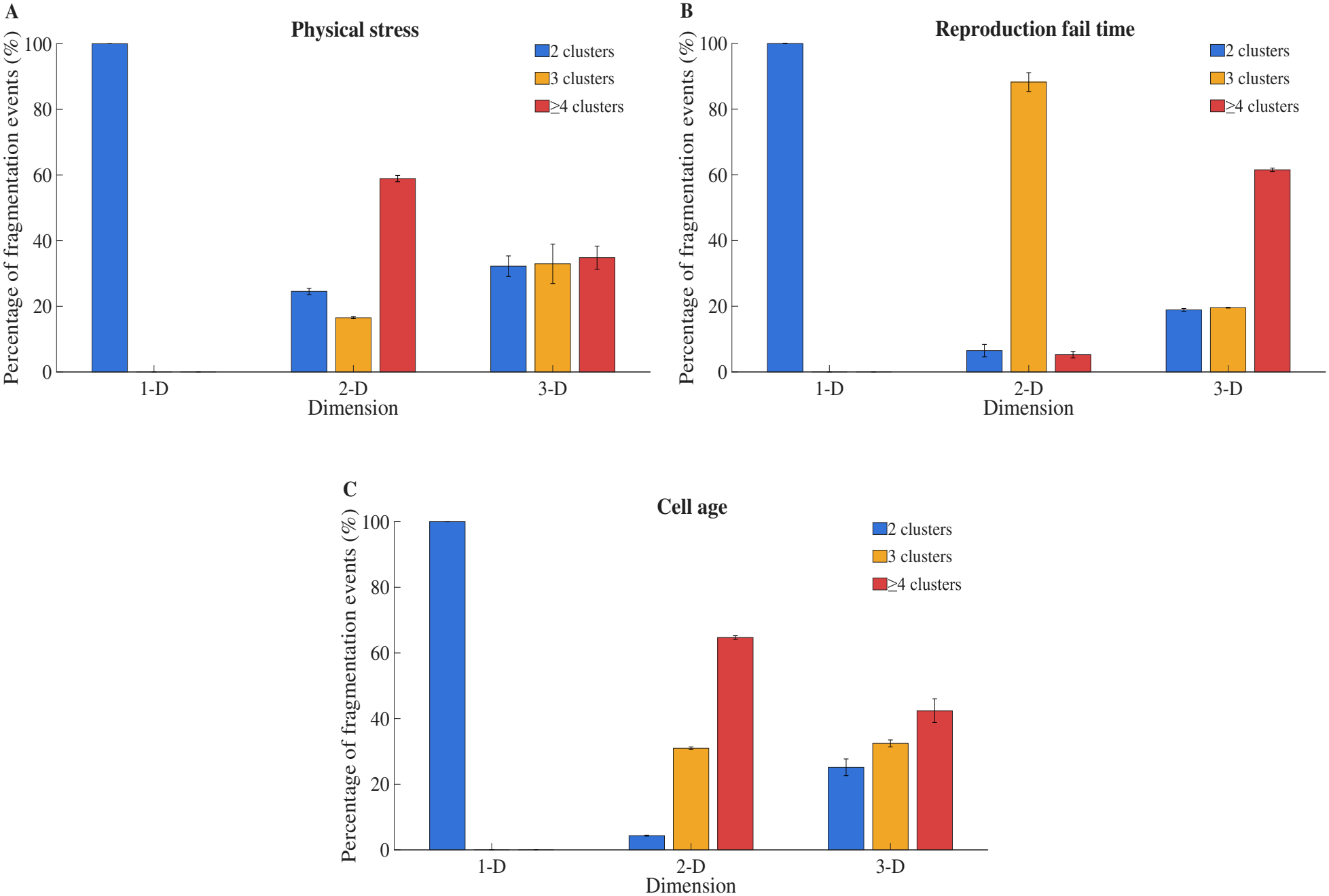
The number of daughters produced by deterministic fragmentation rules. A) A bar graph shows the percentage of fragmentation events using the physical stress rule that result in 2 (blue), 3 (orange), or 4+ (red) daughters in different spatial dimensions. All fragmentation events in 1-D filaments produce two daughters, while the majority of events in higher dimensions result in 3+ daughters. B) As in A), but fragmentation follows the reproduction fail time rule. The most frequent number of daughters differs across dimensions: 2 in 1-D, 3 in 2-D, and 4+ in 3-D. C) As in A), but fragmentation follows the cell age rule. Again, 1-D groups consistently produce two daughters, while in higher dimensions the production of 4+ daughters is the most frequent outcome.

Besides the size and number of daughters, another aspect of a life cycle is the generation time, i.e., the time it takes the multicellular group to reproduce. We might expect some kind of relationship between the size of daughters and the time until reproduction. For example, larger daughters might require longer reproduction times. Fig. 8 shows the time it takes to produce daughters of different sizes, organized by rule and dimension. Contrary to our expectation, there is no significant correlation between daughter size and reproduction time. We do, however, find some general patterns across rules and dimensions. For example, reproduction times generally decrease with increasing dimension, with the exception of 1-D filaments following the reproduction fail time rule. This occurs because in our simulations the fraction of cells able to reproduce increases with dimension. If we compare rules, we see that the reproduction fail time rule yields the fastest life cycle. Unlike the accumulation of physical stress and cell age, reproductive failure occurs in many different spatial locations. Following a fragmentation event, a daughter group may still have cells that cannot reproduce and will soon trigger the reproduction fail time rule. By comparison, fragmentation induced by cell age or physical stress often acts as a type of reset, requiring a renewed accumulation of age or physical stress before another fragmentation event is triggered.

**Figure 8.**
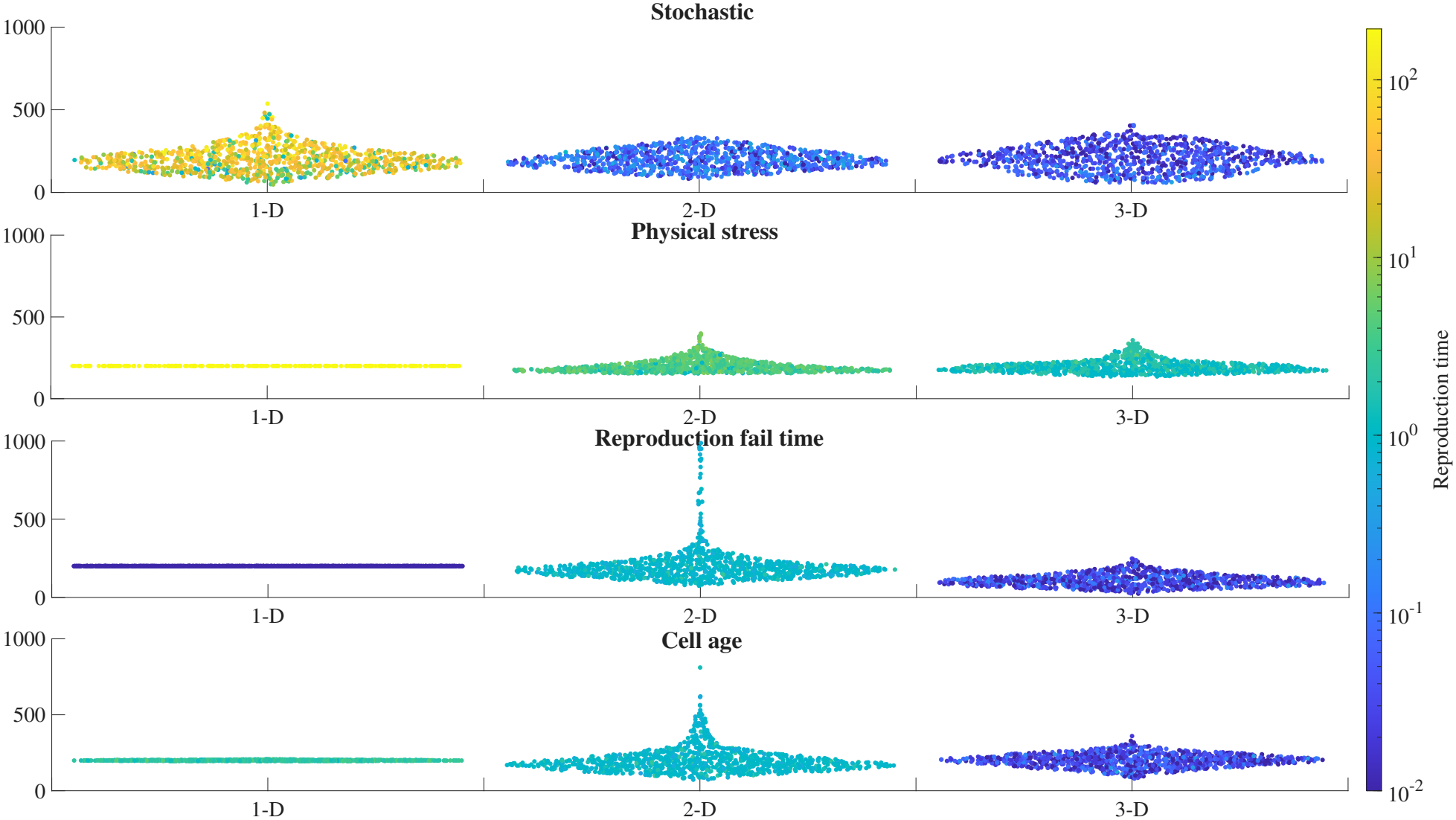
Distribution of daughter sizes and reproduction times. The violin plots show the daughter size distributions in 1-D, 2-D, and 3-D for 1,000 fragmentation events following different rules. Each dot represents a fragmentation event and is colored according to the time elapsed since the previous fragmentation event, from 0.01 (dark blue) to 100 (yellow). The reproduction times vary across dimensions and rules. The physical stress rule produces the longest times in each dimension, and the reproduction fail time rule produces the shortest—despite occasionally giving rise to large daughters. In general, reproduction times are shorter in 3-D than in 2-D or 1-D—with the only exception arising in 1-D filaments that use the reproduction fail time rule.

Finally, we consider the structure of the multicellular life cycle. Even though there is variation in key aspects of the life cycle, a characteristic life cycle may emerge. In the context of our model, a life cycle requires that a group reproduces at some size *n* and that its largest daughter subsequently reproduces at the same size. To identify such life cycles, we focus on adult-daughter pairs. For each combination of dimension and fragmentation rule, we construct a network in which nodes represent group sizes and edges represent reproduction events. We bin group sizes into windows of 10 cells so as to reduce variability. If a group of size *n* fragments to produce a group of size *m* as its largest daughter, we draw an edge between nodes *n* and *m*. Each edge is weighted by how often the particular fragmentation event occurs. Fig. 9 shows examples of the resulting networks for deterministic and stochastic rules. Underneath each network, we display the edge with the highest weight, corresponding to the most frequent adult-daughter pair.

**Figure 9.**
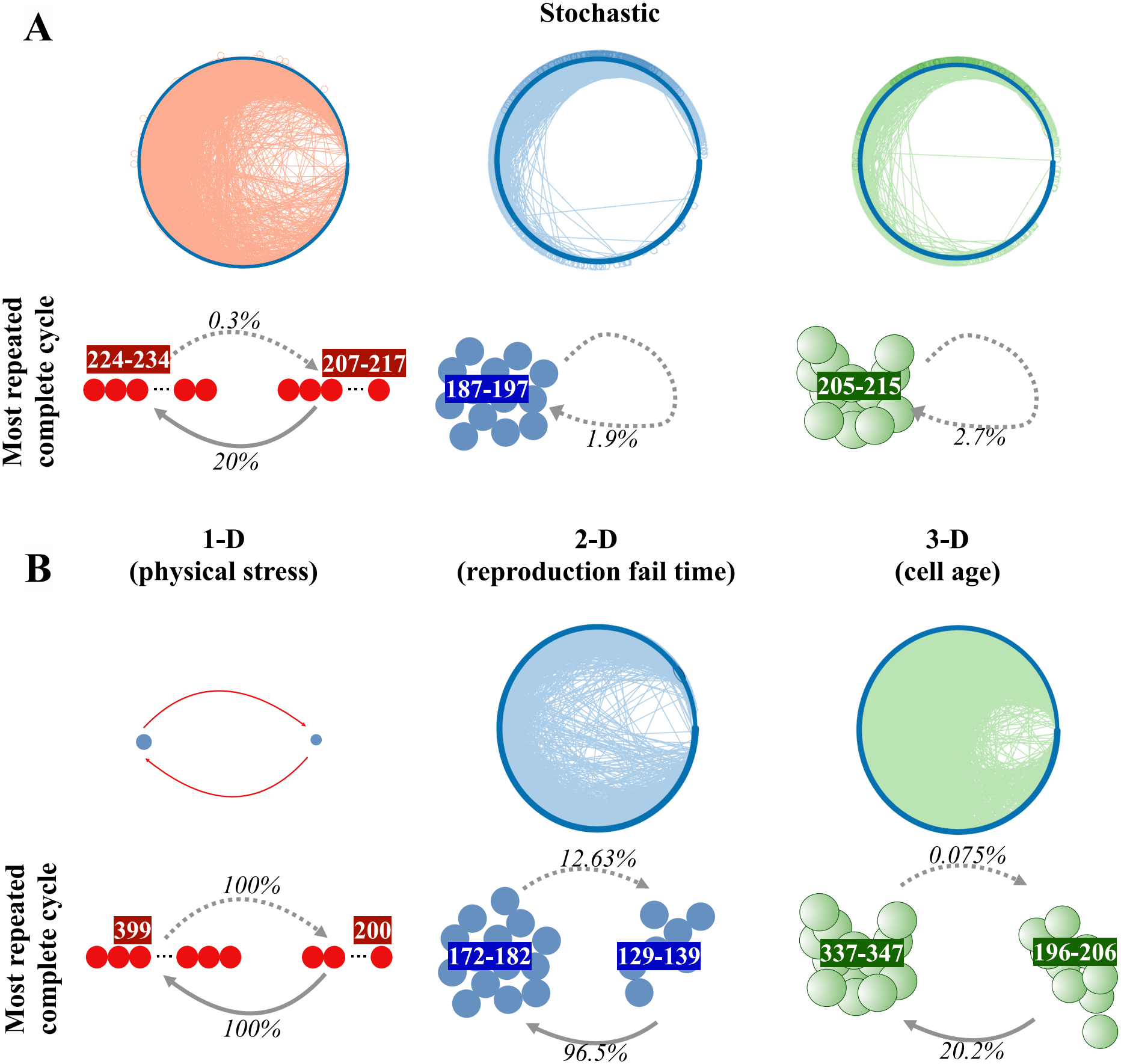
The most common life cycles across spatial dimensions. A) Circular networks show the transitions between mother-daughter pairs with nodes representing group sizes (in bins of 10 cells) and edges representing fragmentation events. The nodes are arranged counterclockwise in order of increasing size, with the smallest at 0 degrees. The line diagrams below the networks show the edge with the highest weight (mother-daughter pair). The dashed gray line shows the percentage of fragmentation events it represents, while the solid line (if it is present) indicates how often the resulting daughter next reproduces at the same adult size. For this stochastic case, the most common life cycle is in 3-D and only represents 2.7% of fragmentations. B) Similar to A), but we choose the most repeatable life cycle in each dimension. In 1-D, the physical stress rule produces a life cycle that occurs 100% of the time after the transient phase. Adults split to produce two similarly sized daughters that grow back to the same adult size. In higher dimensions, the most common life cycle is less regular such that in 3-D the most common life cycle is less than one-hundredth as frequent as when using the stochastic rule.

We find no characteristic life cycle emerges when fragmentation follows the stochastic rule, and there may even be more regularity in higher dimensions. For deterministic rules, the extent to which characteristic life cycles emerge depends on the rule and the spatial dimension. In one dimension, the physical stress rule produces a perfectly precise life cycle in which an adult splits in half to produce two daughters of 200 cells each. In 2-D, the reproduction fail time rule produces the most regular life cycle, but it occurs in only approximately 12% of fragmentation events. In 3-D, no deterministic rule produces any characteristic life cycle: the most common life cycle under the stochastic rule occurs more than 100 times as frequently as the most common life cycle under any deterministic rule.

## Discussion

Early multicellular groups can take different forms, and these differences can play a significant role in shaping their evolution [9, 19, 22, 27, 31, 46, 47]. Here, we consider the role of an underexplored aspect of group structure: the spatial dimension. We model a simple type of multicellularity and vary whether cells reproduce to give rise to 1-D filaments, 2-D sheets, or 3-D trees. We compare how these different spatial dimensions affect the control and expression of the multicellular life cycle. We connect multicellular reproduction to different types of cell-level information and investigate to what extent the resulting multicellular life cycle can be regulated. We find that while some types of information can enable precise life cycle control in 1-D filaments, they fail in higher dimensions. Life cycles in both 2-D and 3-D exhibit considerable variation in many aspects, including the size of the parent group at reproduction, the number and size of daughter groups, and the timing of reproductive events. Even with deterministic rules governing multicellular reproduction, the most common life cycles in higher dimensions are observed infrequently, to the extent that stochastic fragmentation produces a more regular life cycle in 3-D. These results highlight the significant challenges faced by early multicellular organisms in controlling their life cycles in 2-D and 3-D worlds with simple cell-level regulatory mechanisms.

The evolution of multicellular organisms from unicellular ancestors is a multi-step process [48–50]. An abundance of empirical systems have revealed that the initial step leading to the formation of simple replicating groups is relatively easy, often requiring only a single mutation [8, 28, 29, 51]. However, the resulting multicellularity is far from resembling the complex forms of extant multicellular organisms. A key missing step is the evolution of developmental regulation, which brings the multicellular life cycle under genetic control [15, 33, 34]. Our study is concerned with this step, and it explores the capacity of early multicellularity to regulate a life cycle. Specifically, we consider whether multicellularity in the form of simple fragmenting groups of cells can regulate a life cycle using information sources commonly available to single cells. Our findings indicate that this is particularly difficult for fragmentation-based multicellularity in spatial dimensions beyond filaments (1-D), suggesting that precise control of a life cycle may require multiple mutations or evolved mechanisms of coordination. Indeed, our results indicate that stochastic fragmentation may even provide benefits relative to simple developmental control in higher spatial dimensions. These results could help explain the persistence of stochastic fragmentation as a mode of multicellular reproduction [9, 31, 52].

In this study, we considered one kind of multicellularity, in which the breakage of a single cell-cell connection gives rise to group reproduction. The reason that such fragmenting groups run into difficulties controlling a life cycle in higher dimensions (2-D and 3-D) lies in their group structure. Groups composed of the same number of cells can have different configurations, in terms of both how cells are connected and how information is distributed across cells. This means that two groups passing through the same life history stage in terms of cell number can experience vastly different outcomes. Not all types of multicellularity face this problem. In the case where group reproduction is tied to a phenotypic switch— say as occurs in the *Pseudomonas fluorescens* model system [53]— a cell that switches its state would leave the group and eventually give rise to a new daughter group. This single-cell phase of the life cycle would cause the multicellular group to repeatedly develop from a common starting point, circumventing the issues faced by fragmenting groups [2, 54]. Moreover, a common starting point would effectively reset some information sources [55] and allow selection to act on a more reliable propagation of information, affording more precise control of the multicellular life cycle. Control of the life cycle may be a key benefit provided by single-cell phases and account for their abundance in the life cycles of complex multicellular organisms [56].

Our results draw a distinction between life cycles with single-cell bottlenecks and single-cell phases. Although we consider multicellular life cycles where groups grow in different spatial dimensions, from a graph-theoretic perspective all groups are similar in structure in that they are acyclic trees. The main difference between spatial dimensions concerns how many connections individual cells can have, i.e., the degree distribution of nodes. All cells in 1-D filaments have two cell connections except the two terminal cells, but cells in 3-D clusters can theoretically have between 1 and 12 connections—though in practice, volume constraints mean that the upper limit is never observed. In all dimensions, repeated fragmentation causes cells within a given group to be genetically “close”, so that if a mutant did arise, it would segregate quickly [28, 57, 58]. This feature has been studied in other papers that model this group structure, particularly in work based on the yeast snowflake experimental system [13]. It has also been argued that because of this fact, reproduction in such fragmenting groups can be viewed as going through single-cell bottlenecks [28, 35]. We note though that this type of single-cell bottleneck does not necessitate a single-cell phase. Thus, while both may afford the same kinds of benefits in terms of producing clonal groups, they do not offer the same precision in terms of life cycle control—they represent a difference between genetic control and information control.

Studies of the early evolution of multicellularity have placed considerable emphasis on whether groups form via clonal reproduction or aggregation. A central result from these studies is that aggregative multicellularity may be a less fertile starting point for the evolution of complex multicellularity [11, 13, 59]. One reason for this result is that multicellular groups can be formed by different genotypes, which can interfere with the evolution of cooperative traits and, in the extreme case, can lead to the emergence of exploitative types, i.e., cheaters [60, 61]. Our work does not consider the evolution of cooperation per se, but it does consider the evolution of coordination, represented as regulating the multicellular life cycle. In this regard, aggregative multicellularity is likely to also be at a disadvantage [62]. Even when all cells are genetically identical, without mechanisms controlling the aggregation phase and regulating which cells bind to which [63], two aggregative groups of the same size are unlikely to have the same structure. Consequently, the information structure of groups is likely to differ, making precise life cycle control difficult without other mechanisms for coordination.

In this study, we explored the impact of spatial dimension on life cycle regulation in a simple form of fragmentation-based multicellularity. We considered three sources of basic information available to individual cells and found that they facilitate precise regulation in 1-D but not in higher dimensions. It is unknown how general these limitations are in higher dimensions, especially given the many other possible fragmentation rules, information sources, and forms of multicellularity. Moreover, unicellular organisms possess a diverse toolkit of traits, including cell differentiation and signaling, which may be co-opted to regulate multicellular development [4, 29, 64, 65]. Our results suggest that the regulatory potential of these traits may depend on the spatial structure of multicellular groups. Mechanisms that constrain variation in group structure [20] may improve the reliability of cell-level information and thereby facilitate life cycle control. The initial form of multicellularity may thus create or restrict opportunities for the evolution of developmental regulation and increased multicellular complexity.

